# Shared functional organization of predictive and reactive control in human dexterous manipulation

**DOI:** 10.64898/2026.12.05.771563

**Authors:** William P. Noll, Yen-Hsun Wu, Marco Santello

## Abstract

Successful movement requires the nervous system to predict the consequences of our actions and rapidly correct errors when those predictions are wrong. During dexterous manipulation, these corrections must control object position and orientation while maintaining a stable grasp. How sensory feedback is integrated with anticipatory control of digit forces to simultaneously attain these two goals remains unclear. We addressed this question by unpredictably changing object mass or torque to elicit sensory prediction errors that challenged either object lifting or orientation control. We decomposed thumb and index fingertip forces into grasp force that maintains object stability and manipulation forces responsible for object position and orientation control. Because object properties varied unpredictably across trials, at object lift onset forces initially reflected properties experienced on the preceding trial. However, once sensory feedback revealed a mismatch between expected and actual object properties, corrective responses were highly selective. Changes in torque produced rapid adjustments in the manipulation force controlling object orientation, whereas changes in mass altered the manipulation force responsible for lifting the object. Meanwhile, grasp force initially reflected prior experience but showed little systematic correction after object lift, even as sensory information about the prediction error became available following manipulation onset. These findings reveal, for the first time, that rapid feedback selectively modifies task-relevant components of motor output, mirroring responses when object properties are predictable. We conclude that a common functional organization links predictive and reactive control, providing a general principle for how the nervous system achieves stable yet flexible behavior during dexterous actions.

## Introduction

Sensorimotor control combines predictions based on memory with sensory feedback to correct errors during movement, enabling flexible behavior (Miall & Wolpert, 1996; Shadmehr et al., 2010; Todorov & Jordan, 2002). For example, imagine lifting a carton of milk that you expect to be full, only to find that it is empty. Your initial finger forces reflect your expectation of the carton’s weight. As the carton unexpectedly accelerates rapidly upward, sensory feedback rapidly tells you that the object is lighter than anticipated, prompting corresponding force adjustments. Predictive control is thought to rely on internal models implemented across distributed sensorimotor circuits, with the cerebellum playing a key role in using prior experience and motor-command-related information to anticipate the sensory and mechanical consequences of an action (Ebner & Pasalar, 2008; Miall et al., 2007; Miall & Wolpert, 1996; Popa & Ebner, 2019; Streng et al., 2022; Wolpert et al., 1998; Zobeiri & Cullen, 2024). These predictions enable forces to be specified prospectively, such as by scaling fingertip forces to the expected weight of an object. In contrast, reactive control relies on feedback pathways that correct sensory prediction errors (SPEs) by flexibly incorporating sensory evidence (e.g., the actual weight of the milk carton) and task demands (e.g., the goal of controllably lifting the carton) to shape an ongoing movement (Franklin & Wolpert, 2011; Scott, 2004).

This prediction-and-correction framework has been widely used to study object manipulation. Before lifting an object, people scale their grip and load forces – the fingertip forces perpendicular and tangential to the contact surface, respectively – based on their estimate of the object’s weight built through sensorimotor memory of previous manipulations. However, when the object is heavier or lighter than expected, SPEs arise as the object’s vertical acceleration occurs later or earlier than predicted. These unexpected object dynamics alter the load (tangential) forces acting at the fingertips, prompting rapid, coordinated adjustments in grip and load forces (Johansson & Westling, 1988a, 1988b).

Much of our current understanding of predictive and reactive control of digit forces is based on manipulation tasks where subjects are asked to lift an object to a specified height and hold it while preventing object slip. Additionally, most previous work has used objects with a symmetrical mass distribution that require subjects to grasp them with thumb and index fingertip facing each other (Flanagan & Beltzner, 2000; Hiramatsu et al., 2015; Kinoshita et al., 1997; McGarity-Shipley et al., 2023; Quaney et al., 2003). When these conditions are met, grip and load forces can be analyzed in terms of their distinct functional roles in preventing object slip and lifting it, respectively. However, this analytical approach does not generalize to dexterous manipulation tasks in which digit forces must be coordinated to accurately control both object position and orientation (pose) (Noll et al., 2024). Thus, understanding the interplay between predictive and reactive control mechanisms of digit forces requires an analytical approach that can be applied to dexterous manipulation tasks. We have recently proposed the “*manipulation and grasp force decomposition*” (MGFD) framework in combination with a task that requires dexterous control of object pose. This approach separates digit forces into grasp force (*F_G_*) responsible for slip prevention and manipulation force (*F_M_*) responsible for object pose control (Wu and Santello, 2023; Noll et al., 2024).

The MGFD framework provides an opportunity to revisit how predictive and reactive control mechanisms regulate digit forces in response to SPEs during dexterous object manipulation. As reported by previous research for grip force modulation (Flanagan & Johansson, 2002; Johansson & Westling, 1984; Seo, 2009; Westling & Johansson, 1984), we found that when subjects can predict object properties on a trial-to-trial basis, *F_G_* is consistently set substantially above the minimum *F_G_* required to prevent object slip. This finding supports the notion that humans prioritize grasp stability over effort minimization. However, a novel observation was that *F_M_* is significantly modulated from onset to end of manipulation, whereas *F_G_* remains invariant. These findings suggest that *F_G_* is controlled by feedforward mechanisms *before* the onset of manipulation. In contrast, *F_M_* control relies on online sensory feedback to monitor accurate object pose control *during* object manipulation.

The above findings were obtained when subjects could predict object properties on a trial-to-trial basis. Thus, the predominant roles of feedforward versus feedback mechanisms in the control of *F_G_* and *F_M_*, respectively, might not fully capture the operating range of neural mechanisms responsible for their coordination, which should include the organization of corrective force responses to SPEs. This important gap motivated the design of the present study, where we unpredictably changed object mass or torque to induce SPE of *F_G_* and *F_M_*, allowing us to infer the neural mechanisms underlying their corrective responses. We expected these responses to range from short-latency, context-independent spinal reflexes to long-loop, context-dependent reflex responses (Kurtzer, 2015; Marsden et al., 1976; Pruszynski & Scott, 2012).

We envisioned two alternative outcomes, whereby SPEs would trigger global corrective responses of both *F_G_* and *F_M_*, or selective *F_G_* and *F_M_* responses. The former outcome implies a ‘crosstalk’ in how these forces are temporally coordinated in response to SPEs, whereas the latter outcome would imply that the organization of *F_G_* and *F_M_* corrective responses reflects the functional role of each force type in response to the SPE. We hypothesized that the neural circuitry responsible for feedback vs. feedforward control of *F_M_* and *F_G_* involved with anticipatory control of dexterous manipulation will also be involved with SPE-induced *F_M_* and *F_G_* responses. Therefore, we predicted that (1) SPEs would trigger feedback-mediated *F_M_* corrective responses to lift the object and restore object pose control during manipulation, and (2) subjects would not implement *F_G_* corrective responses after object lift onset despite acquiring sensory feedback about object properties.

## Methods

### Participants

We recruited twenty right-handed (self-reported) adults (ten males and ten females; average age ±SD: 20.9 ±1.8 years). All individuals had no history of neurological disorders and normal or corrected vision. All participants were naïve to the purpose of the study and provided written consent in accordance with the Declaration of Helsinki approved by the Institutional Review Board of Arizona State University.

### Experimental apparatus

We asked participants to grasp and manipulate a custom-made grip device with the thumb and index finger. A detailed description of the grip device can be found in our previous work (Noll et al., 2024). Briefly, the device consists of a custom-made vertical handle connected to a horizontal base (**Fig. 1A**). We used two six-component force/torque (F/T) transducers (Nano 25, ATI Industrial Automation, Garner, NC, USA) to measure forces and moments of forces exerted by each digit at sampling rate of 1 kHz. We tracked the position and orientation of the object through a ten-camera active infrared marker motion capture system (Impulse, PhaseSpace Inc., San Leandro, CA, USA; sampling rate: 480 Hz). We customized a LabVIEW program (National Instruments, Austin, TX, USA) to stream kinetic and kinematic data to the host computer.

**Figure 1.**
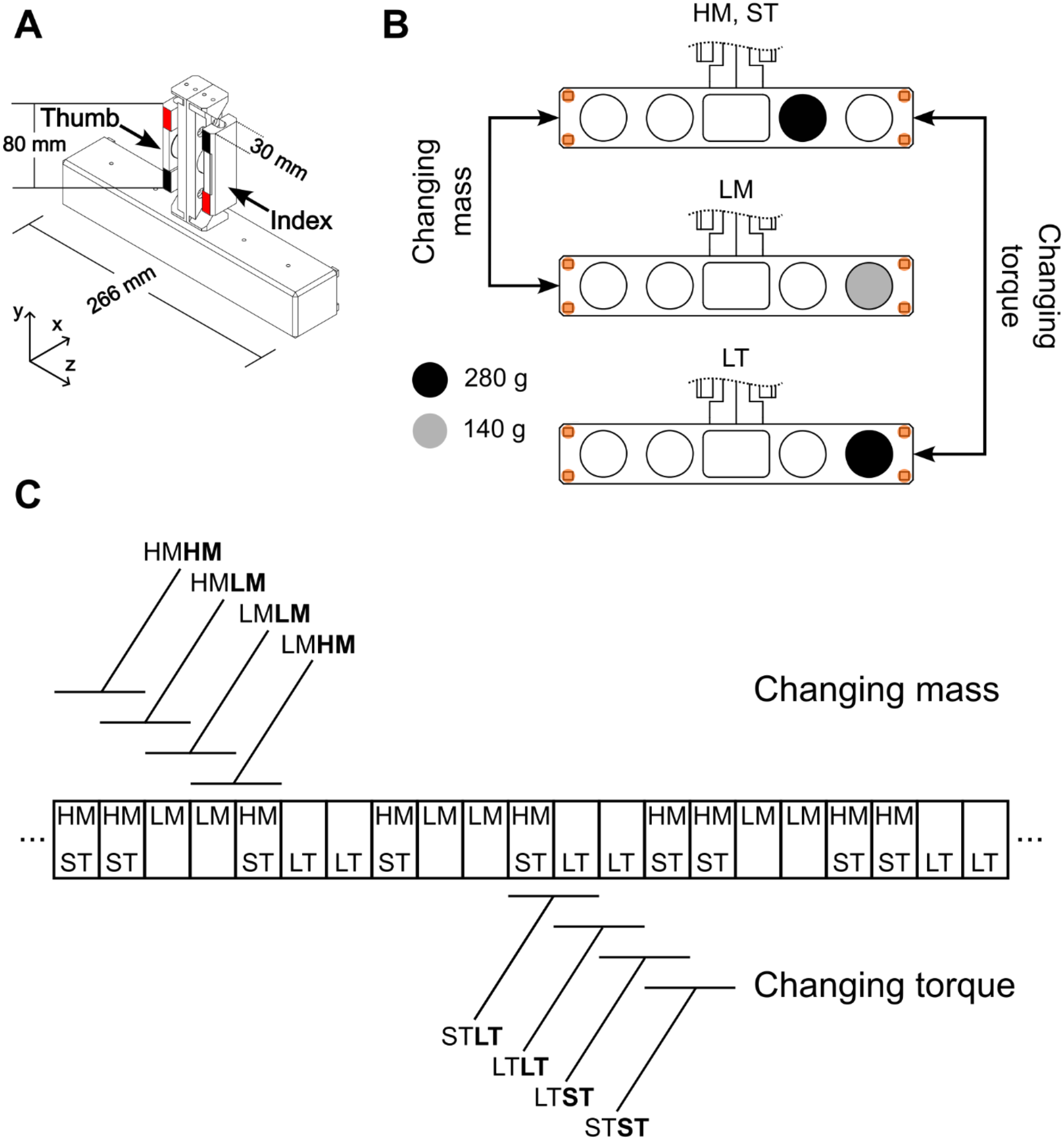
*Grip device, experimental conditions and pseudo-randomization of object properties*. **A.** The grip apparatus features a vertical handle instrumented with 3D force/torque sensors alongside a horizontal base for placing weights to induce an asymmetric mass distribution. Red and black tapes cued subjects about thumb and index finger placement on the graspable surfaces according to the experimental condition (left or right center of mass, L or R CM, respectively). White tape cued digit placement for the experimental condition used to estimate the coefficient of friction. **B.** Object mass and torque combinations used to create two experimental conditions. LM and HM denote light and heavy mass, respectively; ST and LT denote small and large torque, respectively. Experimental conditions were designed to induce changes in either object mass (LM vs. HM/ST) or external torque (HM/ST vs. LT). **C.** The pseudo-random trial sequence of object mass and torque is shown together with pairs of trials for each experimental condition. The block of 21 pseudo-random trials shown was repeated four times. Examples of pairs of trials where mass or torque were pseudo-randomly changed are shown (top and bottom, respectively). The bolded characters in each trial pair denote the experimental condition on the (current) trial used for analysis, whereas the character preceding the bolded characters denotes the experimental condition experienced in the trial before the current trial.

The horizontal base of the device has five compartments for adding an extra mass (0.140 or 0.280 kg) to change the object’s mass and/or mass distribution to create an external torque. The total mass of the object with no added mass was 0.8 kg. We changed the object mass and mass distribution by adding (a) a 280-g mass at +50 and -50 mm, (b) a 140-g mass at +100 and -100 mm, or (c) a 280-g mass at +100 and -100 mm from the center of the object’s horizontal base (**Fig. 1B**). The combination of two masses (140 g, 280 g) and two distances (±50 mm, ±100 mm) at which the mass was placed relative to the center of the object base resulted in three experimental conditions: Heavy Mass/Small Torque (*HM/S*T), Light Mass (*LM*), and Large Torque (*LT*). For both HM and LM conditions, the external torque (*T_EXT_*) on the object with a Right and Left Center of Mass (R CM and L CM, respectively) was -140 and +140 N·mm, respectively. The LT condition resulted in -280 and +280 N·mm *T_EXT_* on the object with R and L CM, respectively.

### Experimental protocol

We asked participants to reach and grasp the instrumented object using the thumb and index fingertip, lift the object while preventing it from tilting, hold it about 20 cm above the table, and return it to its starting location. We note that successful performance of our task requires simultaneous object slip prevention and pose control. Additional details about our task can be found in our previous work (Noll et al., 2024). Briefly, we instructed participants to prevent object tilt in any direction and to pretend they were lifting and holding a glass of water while preventing spillage. Auditory cues prompted the subject to prepare for the reach (“READY”), start reaching for the object (“GO”), grasp, lift, start holding the object stationary and maintaining the pose with minimal tilt (“HOLD”), and replace it on the table and move the hand back to the initial position (“RELAX”). Subjects were given at least 10-s breaks between trials to minimize fatigue.

### Experimental design

The goal of the present study was to evaluate the extent to which the inability to predict object mass or torque magnitude on a trial-to-trial basis affects the modulation of grasp and manipulation forces (the method to compute these forces is described in the *Data Analysis* section). We pursued this goal by combining two approaches: (1) we changed the magnitude of object mass and/or mass distribution in a pseudo-random fashion across trials; and (2) we designed the trial sequence to induce a ‘previous trial’ bias caused by trial *n-1* on trial *n*. Before starting the experiment, we informed subjects that the sequence of object properties presentation was random and thus object properties could not be reliably anticipated on a trial-to-trial basis. To prevent subjects from predicting the change in object property, subjects were asked to close their eyes in-between trials. To ensure similar inter-trial intervals and avoid cueing subjects about the object property being changed on each trial, the experimenter always removed the added mass after each trial. This procedure was performed even when the same object property was used across two consecutive trials.

We changed object mass and mass distribution across trials in an order designed to prevent subjects from reliably predicting upcoming object properties (Gellermann, 1933). These unpredictable changes of object properties created two experimental conditions. Specifically, we changed (a) object mass (light or heavy) while keeping the external torque constant, or (b) object external torque (small or large) while keeping the object mass constant. These two conditions enabled two comparisons: (1) heavy versus light mass (*HM* and *LM*, respectively; **Fig. 1B**) which challenges translational object slip prevention but has the same requirement for object orientation control (invariant external torque); and (2) large versus small external torque (*LT* and *ST*, respectively, **Fig. 1B**) which challenges object orientation control but has the same requirement for translational object slip prevention (invariant object mass).

To ensure a natural grasp configuration, grasping and manipulation of the object with the L or R CM require the thumb to be positioned higher or lower than the index finger, respectively. As the location of the added mass was hidden from view, participants were cued about where to position the thumb relative to the index finger by color-coded tape on the graspable surfaces (**Fig. 1A**). The length of each tape was sufficiently large (23 mm) to enable participants comfortable and natural positioning of the digits. For the L CM conditions, red tape cued participants to place the thumb higher than the index fingertip, whereas for the R CM conditions, black tape cued participants to place their thumb lower than the index fingertip. To familiarize participants with the task and protocol, three trials were performed with no added mass to the object before each session. The torque direction (L or R CM) was blocked, and trials involving different object properties (HM/ST, LT, and LM) were presented in a pseudorandom order within each block.

All participants were tested in a blocked and pseudo-random presentation of object mass and external torque conditions. Half of the participants (*n* = 10) started with the blocked condition followed by the pseudo-random condition, whereas the other half (*n* = 10) started with the pseudo-randomized condition followed by the blocked condition. Participants performed the second condition at least one week after performing the first condition. As described in our previous work on the blocked condition (Noll et al. 2024), we found no significant difference in any of the dependent variables from participants who performed the pseudo-random condition before the blocked study versus participants who performed the blocked study before the pseudo-random condition (*t*_16.34_ = 1.87, *p* > 0.05).

### Data processing

We resampled kinematic and kinetic data offline at 250 Hz before temporally aligning resampled data through custom software written in MATLAB (MathWorks Inc., Natick, MA, USA). We first low-pass filtered all data at 30 Hz with second-order, zero-lag Butterworth filters. Digit forces were analyzed from object contact to static hold. For each digit, contact time was identified by first locating the peak resultant force and then searching backward to the earliest time point at which the digit force magnitude was below 0.5 N and the force rate was below 10 N/s. This criterion was applied to both digits, and the largest of these two time points was used to define object contact. Similarly, object lift onset was found by finding the time point at the maximum object height and then searching backwards to find the first time point at which the object height was less than 1 mm with a velocity less than 5 mm/s. The end of object lift was computed by searching forwards in time from the hold cue trigger and saving the first time point at which object velocity was lower than 75 mm/s (Noll et al., 2024).

### Data analysis

*Digit force decomposition into grasp and manipulation forces.* Digit forces were decomposed into grasp and manipulation forces as described in Wu & Santello (2023). Briefly, we estimated each digit force vector applied at its point of application (center of pressure, CoP). We represented these contact forces and the moment of force exerted by each digit at the contact surface in the object-center coordinate frame as a generalized force vector, *F⃑_C_*. An overall grasp map (G) written based on the force application locations of each digit using the soft finger contact model assumption (Murray et al., 1994) was implemented to transform these forces to the origin of the object-center coordinate frame. We define the grasp force (*F_G_*) responsible for preventing object slip and not causing any motion of the object as the internal force that lies in the null space of G (Bicchi, 1995; Mason & Salisbury, 1985). We computed the manipulation force required to control object pose (*F_M_*) by subtracting *F_G_* from the total finger force (eq. 1).

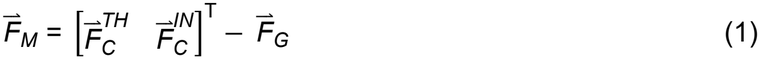

where TH and IN denote thumb and index finger, respectively. Our analysis focused on the vertical-tangential and surface-normal components of *F_M_* in the *y-z* grasp plane (**Fig. 1A**), *^y^F_M_* and *^z^F_M_*, respectively. These two components are characterized by distinct functional roles: *^y^F_M_* is responsible for object position and orientation control, whereas *^z^F_M_* contributes to object orientation control. Because of its dual role, *^y^F_M_* could have been affected by changes in both mass and torque. However, consistent with our previous findings (Noll et al. 2024), *^y^F_M_* was only sensitive to object position control associated with changes in object mass (**Supplemental Figure 1**). Therefore, our results focus on *^y^F_M_* sensitivity to changes in object mass (vertical translation) and *^z^F_M_* sensitivity to changes in object torque (rotation on the *y-z* plane, **Fig. 1A**).

#### Minimum and excessive grasp force

We first computed the translational coefficient of friction which is defined as the ratio between the minimal finger force normal to the graspable surface required to prevent slip and the tangential finger force measured at the object slip onset (Westling & Johansson, 1984) using the same object release task described in Noll et al. (2024). We then estimated the minimal *F_G_* required to prevent object slip, *F_G_^min^*, using an optimization process (see Wu & Santello, 2023 for details). The magnitude of *F_G_^min^* was computed as 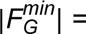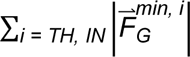. Lastly, *F_G_^min^* was low-pass filtered with a cut-off frequency of 5 Hz with a second-order, zero-lag Butterworth filter. We defined excessive grasp force, *F_G_^EX^*, denoting *F_G_* chosen by the subject above the mechanically obligatory *F_G_^min^*, as the difference between the magnitude of *F_G_* and *F_G_^min^*, i.e., *F_G_^EX^* = |*F_G_*| − |*F_G_^min^*|. Excessive grasp force is conceptually related to the “safety margin” defined in classical precision-grip studies as the grip force above the minimum required to prevent slip (Westling & Johansson, 1984). However, as our measure is computed from the decomposed grasp force and for consistency with our previous work (Noll et al., 2024; Wu & Santello, 2023), here we use the term excessive grasp force.

### Characterization of previous-trial bias on digit forces

In our previous work, we found that the Gellermann trial sequence also causes a previous trial bias: on trial *n*, subjects exert a compensatory torque in the same direction of the external torque experienced on trial *n-1* (Lukos et al., 2013). In the present study and for each CM block, we used one HM/ST trial followed by four repetitions of a sequence of 21 trials: HM/ST, LM, LM, HM/ST, LT, LT, HM/ST, LM, LM, HM/ST, LT, LT, HM/ST, HM/ST, LM, LM, HM/ST, HM/ST, LT, LT, HM/ST. Importantly, the trial sequence contained an equal number of trial pairs (*n* = 12; **Fig. 1C**) in each CM block. Regarding changes in object mass, we presented “heavy to light mass trials” (HM**LM**) and “light to heavy mass trials” (LM**HM**), whereas regarding changes in object torque, we presented “large to small torque trials” (LT**ST**) and “small to large torque trials” (ST**LT**). Lastly, regarding no changes in object property across two consecutive trials, we presented HM**HM**/ST**ST** trials, LM**LM** trials, and LT**LT** trials. Subjects performed 85 trials (1 HM/ST trial at the beginning of the sequence, followed by 21 trials x 4 repetitions) per CM block. **Figure 1C** shows one portion of the trial sequence that includes changes in object mass and torque.

In our pseudo-random sequence, previous-trial bias is defined by a difference in the modulation of digit forces at the onset of manipulation on the *current trial* as a function of the object property experienced on the *previous trial*, e.g., small or large torque (ST or LT, respectively; **Fig. 1C**). If the object property experienced on the previous trial biases digit force modulation on the current trial, one would expect digit force modulation to reflect the object property experienced in the previous trial. Note that this previous-trial bias is traditionally quantified by measuring digit forces at object lift onset, i.e., before somatosensory, tactile and/or visual feedback about the object property on the current trial is acquired throughout object lift. For example, the *F_M_* normal component responsible for controlling object orientation (*^z^F_M_*) at object lift onset on the current trial was expected to be larger when the current trial was preceded by a large-torque trial (LT**ST**) than when it was preceded by a small-torque trial (ST**ST**; **Fig. 1C**). Conversely, *^z^F_M_* at object lift onset was expected to be smaller when the current trial was preceded by a small-torque trial (ST**LT**) than when it was preceded by a large-torque trial (LT**LT**; **Fig. 1C**).

### Sensory prediction errors caused by changes in object torque and mass

Our trial sequence was designed to bias subjects to modulate *F_G_* and *F_M_* based on the object property they experienced in the previous trial. Thus, the bias induces a sensory prediction error (SPE), i.e., the difference between the predicted sensory consequences of an action and the actual sensory feedback received during the performance of that action (Friston, 2009; Shadmehr et al., 2010; Wolpert & Flanagan, 2001).

We note that, in our protocol, changes in object torque and mass generated distinct types of SPEs. When the external torque applied to the object was greater or smaller than expected, the resulting SPE acquired throughout object lift provided information about both the magnitude and direction of the actual torque after lift onset. Consequently, subjects could respond by generating a compensatory torque to restore and maintain object orientation *during the lift*. In contrast, SPEs arising from changes in object mass depended on whether the object was lighter or heavier than expected.

When the object is lighter than anticipated, lift-off occurs earlier than expected, generating an SPE. During the subsequent lift phase, subjects can sense the actual object mass and may use this information to adjust the vertical-tangential component of the manipulation force, *^y^F_M_*, responsible for lifting the object. Concurrently, tactile feedback associated with the unexpected object dynamics may drive adjustments in *F_G_*, particularly the excessive grasp force component, *F_G_^EX^*, the *F_G_* portion above the minimum grasp force required for a stable grasp, *F_G_^min^*. However, when the object is heavier than expected, the SPE consists of a delay in object lift onset relative to the anticipated time of lift-off. Note that, although subjects are aware that the object is heavier than anticipated, they cannot sense the actual object mass until the object is lifted (McGarity-Shipley et al., 2023). Consequently, the immediate response to the lift-off timing SPE would be limited to increasing *^y^F_M_* in tandem with *F_G_* required to prevent slip before the object begins to accelerate upward. Following lift onset, however, additional adjustments in *F_G_* could be made based on sensory feedback signaling the actual object mass.

### Visualization of F*_G_*^EX^-F*_M_* coordination across task epochs as a function of SPEs

We hypothesized that *F_M_-*related SPEs would trigger feedback-mediated corrective responses to restore object pose control during manipulation, whereas *F_G_* would remain comparatively unchanged after object lift onset. Therefore, to visualize how the coordination between *F_G_* and *F_M_* changed across task epochs, we plotted the z-scores of *F_G_^EX^* versus the two vector components of *F_M_* (vertical-tangential: *^y^F_M_*; surface-normal: *^z^F_M_*) obtained from each participant. The five task epochs of interest were object contact, lift onset, peak vertical velocity, lift end, and hold (1 second after the hold audio cue was played). Data was pooled across both CM blocks and the z-scored trial values were then averaged within each participant, experimental condition, and task epoch. Ellipses were computed from participant means in a two-dimensional *F_G_^EX^*-*F_M_* state space. For changes in object torque, we plotted *F_G_^EX^* versus *^z^F_M_*, whereas for changes in object mass we plotted *F_G_^EX^* versus *^y^F_M_*. Each ellipse was centered on the across-participant bivariate mean, and the directions of its major and minor axes were defined by the eigenvectors of the across-participant covariance matrix. The corresponding semi-axis lengths were obtained from the square roots of the covariance eigenvalues scaled according to Hotelling’s T^2^ distribution. Thus, each ellipse denotes a joint 99% confidence region for the bivariate group mean.

### Statistical analysis

*Linear mixed-effects models.* We analyzed raw trial-level *^y^F_M_*, *^z^F_M_*, and *F_G_^EX^* using linear mixed-effects models in RStudio with R (version 4.6.1) and the lme4, lmerTest, and emmeans packages. Force values were linearly interpolated at 10% increments within each time-normalized epoch (see below). Separate models were fitted for each type of object property change, dependent variable, and epoch. Experimental condition, categorical time bin, and their interaction were modeled as fixed effects. Subjects were modeled as random intercepts to account for across-subject variability. Trial number (nested within subject) was also modeled as a random intercept because each trial contributes 11 normalized time bins. Measurements from the same trial are therefore correlated and cannot be treated as independent observations. Models were fitted using maximum likelihood. Estimated marginal means and their standard errors were obtained for each condition at each time bin.

#### Task epochs

Analyses of torque-change trials focused on epochs from object lift onset to peak vertical velocity because SPEs related to object torque can occur only after object lift onset. For mass-change trials, we analyzed task epochs within two intervals: from object contact to lift onset, and from object lift onset to peak vertical velocity. The rationale for this approach is that SPEs related to object mass can arise both before and after lift onset depending on the directional mass change (see *Sensory prediction errors caused by changes in object torque and mass* section).

#### Quantification of previous-trial bias

To quantify the occurrence of a previous-trial bias, we compared conditions with different previous-trial properties with the same current-trial properties. This corresponds to ST**ST** vs. LT**ST** and LT**LT** vs. ST**LT** for changes in object torque, and HM**HM** vs. LM**HM** and LM**LM** vs. HM**LM** for changes in object mass.

For torque-change conditions, we analyzed data at lift onset because subjects cannot perceive the SPE until object lift onset*. ^z^F_M_* and *F_G_^EX^* values from the lift-onset-to-peak-vertical-velocity epoch were analyzed using linear mixed-effects models as described above. The height of all bar charts represents estimated marginal means across subjects, and error bars represent their model-derived standard errors across subjects. The prespecified previous-trial contrasts were evaluated at each of the 11 time bins; for each contrast, p values were adjusted across bins using the Benjamini-Hochberg procedure.

For mass-change conditions, we analyzed data during the loading phase because the mass-SPE consists of a delay in object lift onset relative to the anticipated time of lift-off (see *Sensory prediction errors caused by changes in object torque and mass).* For mass conditions, we adapted the force-referenced predictive force-rate approach of previous work to estimate the expected time of object lift onset (McGarity-Shipley et al., 2023). Force signals were low pass filtered at 14 Hz before computing *^y^F_M_* and *F_G_* rates. For each participant, the mean *^y^F_M_* at lift onset in LM**LM** trials defined a common reference force. On every mass trial, *^y^F_M_* and *F_G_* rates were sampled at the first upward crossing of 80% of the reference force during the contact-to-lift loading phase. Trial-level rates were averaged within participant and condition, and previous-trial effects were assessed using one-sided paired t tests across participant means.

#### Quantification and latency estimation of corrective force responses

To determine the extent to which subjects corrected SPEs and when corrective force responses emerged, we compared conditions with the same previous-trial property but different current-trial properties: LT**ST** vs. LT**LT** and ST**LT** vs. ST**ST** for changes in object torque, and HM**LM** vs. HM**HM** and LM**HM** vs. LM**LM** for changes in object mass. Estimated marginal means were compared at each of the 11 normalized time bins using the linear mixed-effects models described above. Within each contrast, p values were adjusted across time bins using the Benjamini-Hochberg procedure. For the latency analysis, we focused on *^z^F_M_* and *^y^F_M_* for changes in object torque and mass, respectively. The corrective response onset was defined as the earliest bin at which the contrast reached statistical significance (p < 0.01). Because epoch duration varied across participants, the group-level onset bin was converted to milliseconds separately for each participant. For example, an LT**ST** onset at 10% would be converted to milliseconds by multiplying 0.10 by that participant’s mean time from lift onset to peak vertical velocity across LT**ST** trials. Figure 5 shows the distributions and across-participant means of these converted onset latencies. Differences in latency between the two directions of torque change and between the two directions of mass change were assessed using two-sided paired t-tests, with the significance level set at p < 0.01.

#### Analysis of trial-to-trial adaptation to previous-trial biases

To rule out the possibility of trial-to-trial adaptation (weakening) of the previous-trial bias effect from early to late trials, we initially included *Block Number* as a fixed effect for all dependent variables and experimental conditions. However, we found that none of the dependent variables measured on Block 1 (trials 2-22) were significantly different than those measured on Block 4 (trials 65-85). As this analysis ruled out the possibility of subjects adapting to multiple presentations of given trial pairs in each experimental condition, *Block Number* was not included as a fixed effect in our models.

## Results

**Fig. 2A-D** shows the time course of *^z^F_M_* and *F_G_^EX^*, together with *^y^F_M_* and *F_G_* rates, from all experimental conditions performed by a representative subject (S6). Our unpredictable presentation of object properties was successful in eliciting a previous-trial bias on digit forces and SPEs. At object lift onset, *^z^F_M_* – the *F_M_* component responsible for object orientation control – depended strongly on the torque experienced in the previous trial (top panel, **Fig. 2A**). Specifically, a large torque experienced in trial *n-1* (LT**LT**, black trace) led the subject to exert a larger torque at object lift onset than when he experienced a small torque in trial *n-1* (ST**LT**, purple trace). An opposite pattern was found when the subject experienced a small torque (ST**ST**, gray trace; top panel, **Fig. 2B**) versus a large torque (LT**ST**, blue trace) in trial *n-1*, which biased him to exert a smaller torque at object lift onset in the former condition. Thus, *^z^F_M_* at object lift onset was biased toward the torque experienced in the previous trial. As the manipulation progressed and sensory feedback informed subjects about the torque SPE, *^z^F_M_* converged toward the level appropriate for the object property experienced in the current trial. Similarly, *F_G_^EX^* (bottom panels, **Fig. 2A-B**) was also systematically biased by the object torque experienced at object lift onset in trial *n-1*. This inverse relationship between *^z^F_M_* and *F_G_^EX^* with increasing torque is consistent with our previous findings when object properties were predictable (Noll et al., 2024). However, in contrast to *^z^F_M_*, *F_G_^EX^* remained largely unchanged throughout object manipulation.

**Figure 2.**
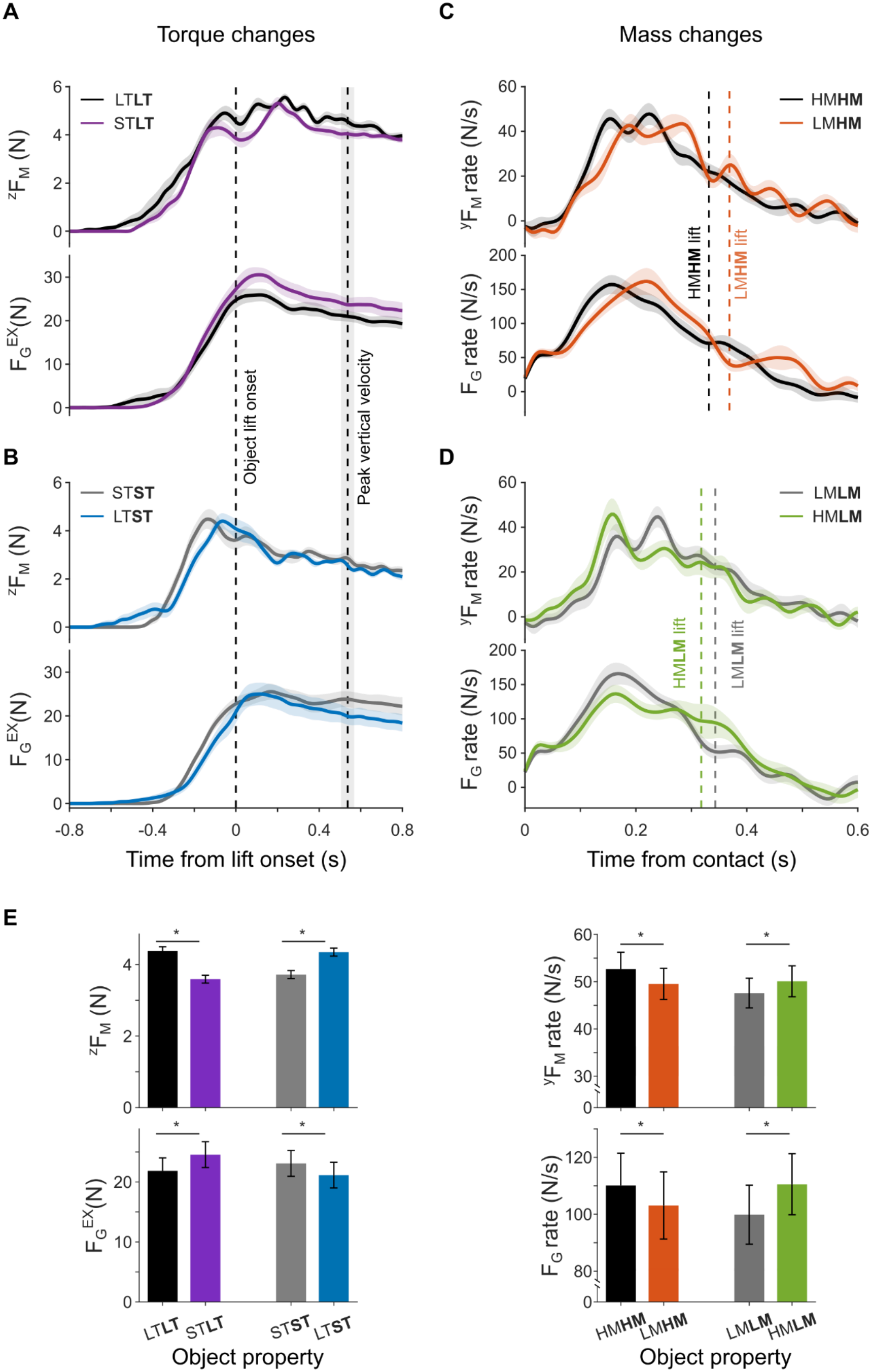
*Previous-trial bias on manipulation and grasp forces: Representative and group data.* **A-D.** In the left column, the time courses of the normal component of manipulation force (*^z^F_M_*) and excessive grasp force (*F_G_^EX^*) from a representative subject are shown aligned to object lift onset (‘0’ on time axis) for torque-change trials. Vertical dashed lines denote object lift onset and object peak vertical velocity. The gray shaded region corresponds to the standard error across trials. In the right column, the rates of the vertical component of manipulation force (*^y^F_M_*) and grasp force (*F_G_*) from the same subject are aligned to object contact (‘0’ on time axis) for mass-change trials. Dashed vertical lines denote the average object lift onset across trials for conditions in which the object was heavier or lighter than expected (orange and green plots, respectively) and consecutively same heavy or light object properties (black and gray plots, respectively). In all plots, each trace denotes the mean of 22 trials pooled across the two CM blocks; shaded regions denote the within-subject standard error across trials. For changes in object torque, blue and purple lines correspond to LT**ST** and ST**LT** conditions, respectively. For changes in object mass, green and orange lines correspond to HM**LM** and LM**HM** conditions, respectively. Black lines correspond to the large torque and heavy mass control conditions (i.e., LT**LT** and HM**HM**). Gray lines correspond to the small torque and light mass control conditions (i.e., ST**ST** and LM**LM**). **E.** For the torque-change conditions, bar heights denote the estimated marginal means at lift onset obtained from linear mixed-effects models. For the mass-change conditions, to obtain representative ^y^F_M_ and F_G_ rate estimates, the mean *^y^F_M_* at lift onset in LM**LM** trials was used as the reference force. The force rates were measured during the loading phase when *^y^F_M_* first reached 80% of the reference force (see *Quantification of previous-trial bias*). Data denote across-participant means (± standard errors). Asterisks denote statistical significance at p < 0.01.

Regarding mass-change trials, we examined the rates at which *^y^F_M_* and *F_G_* increased before object lift onset to identify the expected time of object lift onset (see *Quantification of previous-trial bias)*. These rates, computed from the force time courses, highlight differences in pre-lift force development that are less apparent in the force time courses themselves (**Supplemental Figure 2**). When object mass was changed unpredictably across trials, the mass experienced on trial *n−1* strongly influenced the development of *^y^F_M_*, the force component responsible for lifting the object. The subject anticipated the mass encountered on the previous trial and scaled *^y^F_M_* accordingly. For example, following a heavy-mass trial, subjects generated sufficient *^y^F_M_* to lift the object when the object property was again heavy on the current trial (HM**HM**, black trace; top panel, **Fig. 2C**). However, following a light-mass trial (LM**HM**, orange trace), the initial *^y^F_M_* developed slower and was insufficient when the current object was unexpectedly heavy. The absence of lift-off at the expected time produced an SPE, prompting subjects to gradually increase *^y^F_M_* until the object could be lifted. Conversely, following a heavy-mass trial, subjects initially increased *^y^F_M_* faster than needed to lift an unexpectedly light object (HM**LM**, green trace; top panel, **Fig. 2D**), causing lift to occur earlier than expected. Thus, the rates of both *^y^F_M_* and *F_G_* (**Fig. 2C-D**) were systematically biased toward the mass experienced in the previous trial. The patterns of previous-trial bias on *F_G_* and *F_M_* described for the representative subject were consistent across participants (**Fig. 2E**), demonstrating that the unpredictable presentation of object properties induced a previous trial bias.

Next, we examined how *F_G_* and *F_M_* were modulated across task epochs in response to SPEs. **Figure 3** shows ellipses summarizing the across-subject variability in a two-dimensional *F_M_* vs *F_G_^EX^* state space across distinct epochs of the grasp and manipulation task. The direction of the ellipse major and minor axes are the directions of maximal across-subject variance, whereas the length of the major and minor axes denotes 99% confidence intervals (see *Methods*). All three variables (*^y^F_M_*, *^z^F_M_*, *F_G_^EX^*) were z-scored separately to plot them on a common scale.

**Figure 3.**
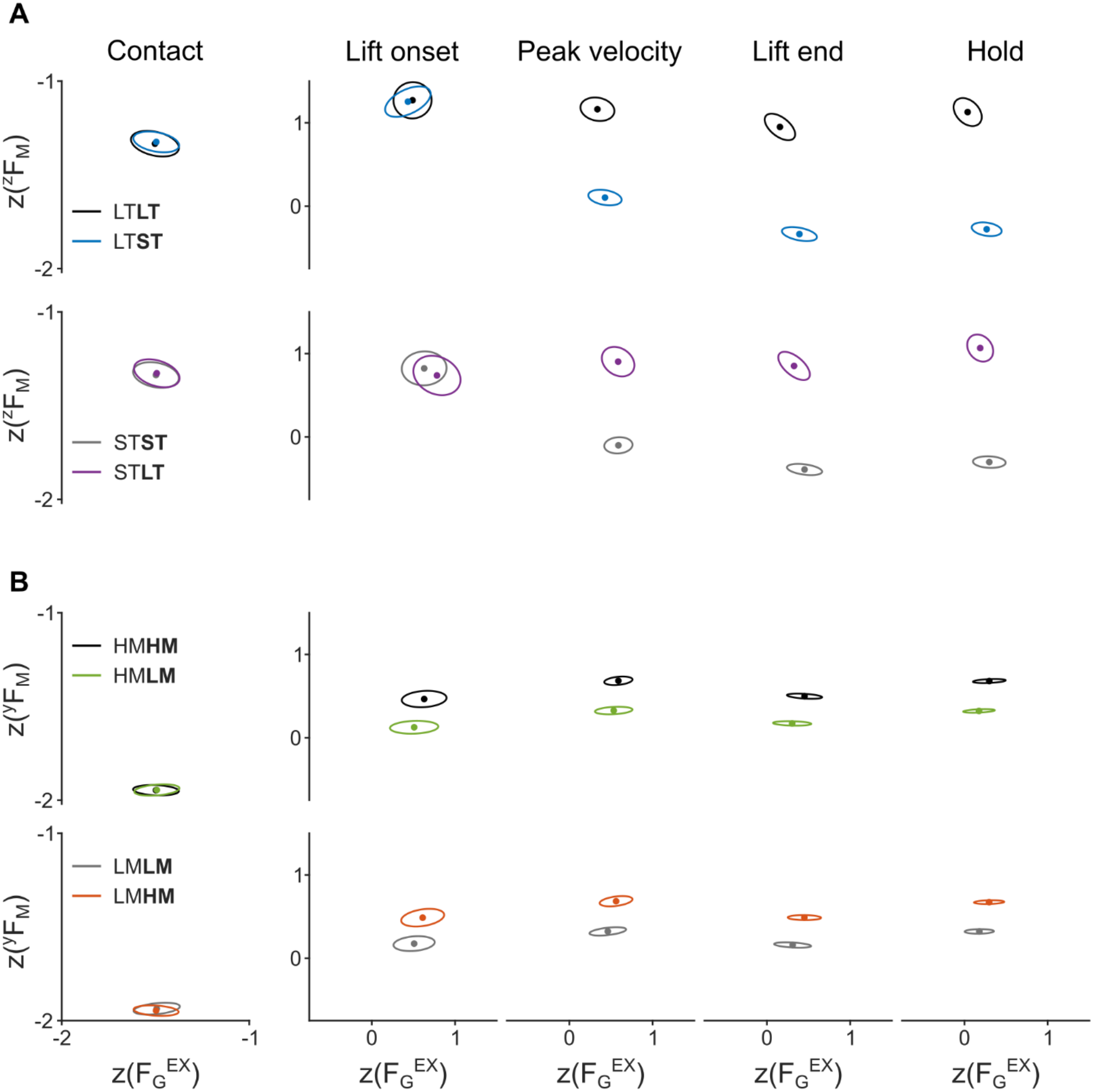
*Corrective force responses from object contact to hold.* Ellipses denote across-subject variability in a two-dimensional *F_M_* vs. *F_G_^EX^* state space. The area of each ellipse denotes a joint 99% confidence region for the bivariate group mean. Top two rows (**A**) show *^z^F_M_* versus *F_G_^EX^* for changes in object torque, whereas bottom two rows (**B**) show *^y^F_M_* versus *F_G_^EX^* for changes in object mass. Data are plotted in a z-scored form. Each column denotes a task epoch. Object hold corresponds to 1 second after the audio cue ‘Hold’ was played. Experimental conditions are color coded using the same format as Figure 2.

### Torque changes

At object lift onset, ellipses for conditions sharing the same previous-trial object torque overlapped. When object torque on trial *n* was smaller than on trial *n−1* (**Fig. 3A** top row), the ellipse shifted downward along the *F_M_* dimension at peak object vertical velocity (LT**ST** vs. LT**LT**; blue ellipse below the black ellipse). In contrast, when object torque on trial *n* was larger than on trial *n−1* (**Fig. 3A** bottom row), the ellipse shifted upward (ST**LT** vs. ST**ST**; purple ellipse above the gray ellipse). Note that little to no changes of the ellipses occurred along the horizontal *F_G_^EX^* dimension.

### Mass changes

We observed a similar pattern for mass changes but on an earlier timescale. At object contact, the ellipses for all conditions overlap. When object mass on trial *n* was lighter than on trial *n−1* (**Fig. 3B** top row), the ellipse shifted downward by object lift onset (HM**LM** vs. HM**HM**; green ellipse below the black ellipse). In contrast, when object mass on trial *n* was heavier than on trial *n−1* (**Fig. 3B** bottom row), the overlapping ellipses had separated by object lift onset, with the ellipse shifted upward (LM**HM** vs. LM**LM**; orange ellipse above the gray ellipse). Again, there was little separation of the ellipses along the *F_G_^EX^* dimension. Thus, across participants, corrective responses to changes in object torque and mass were expressed throughout object lift predominantly through changes in *F_M_* rather than *F_G_^EX^*.

Data shown in **Figure 3** were then analyzed using linear mixed effects models (see *Methods*). For changes in object torque (**Fig. 4**, left column), we focused on the epoch from object lift onset to peak vertical velocity. To identify when corrective force responses emerged, we compared conditions with the same previous-trial torque, but different current-trial torques. Thus, ST**LT** was compared with ST**ST** (purple triangles) and LT**ST** was compared with LT**LT** (blue squares). Color-coded symbols indicate time points at which these conditions differed significantly.

**Figure 4.**
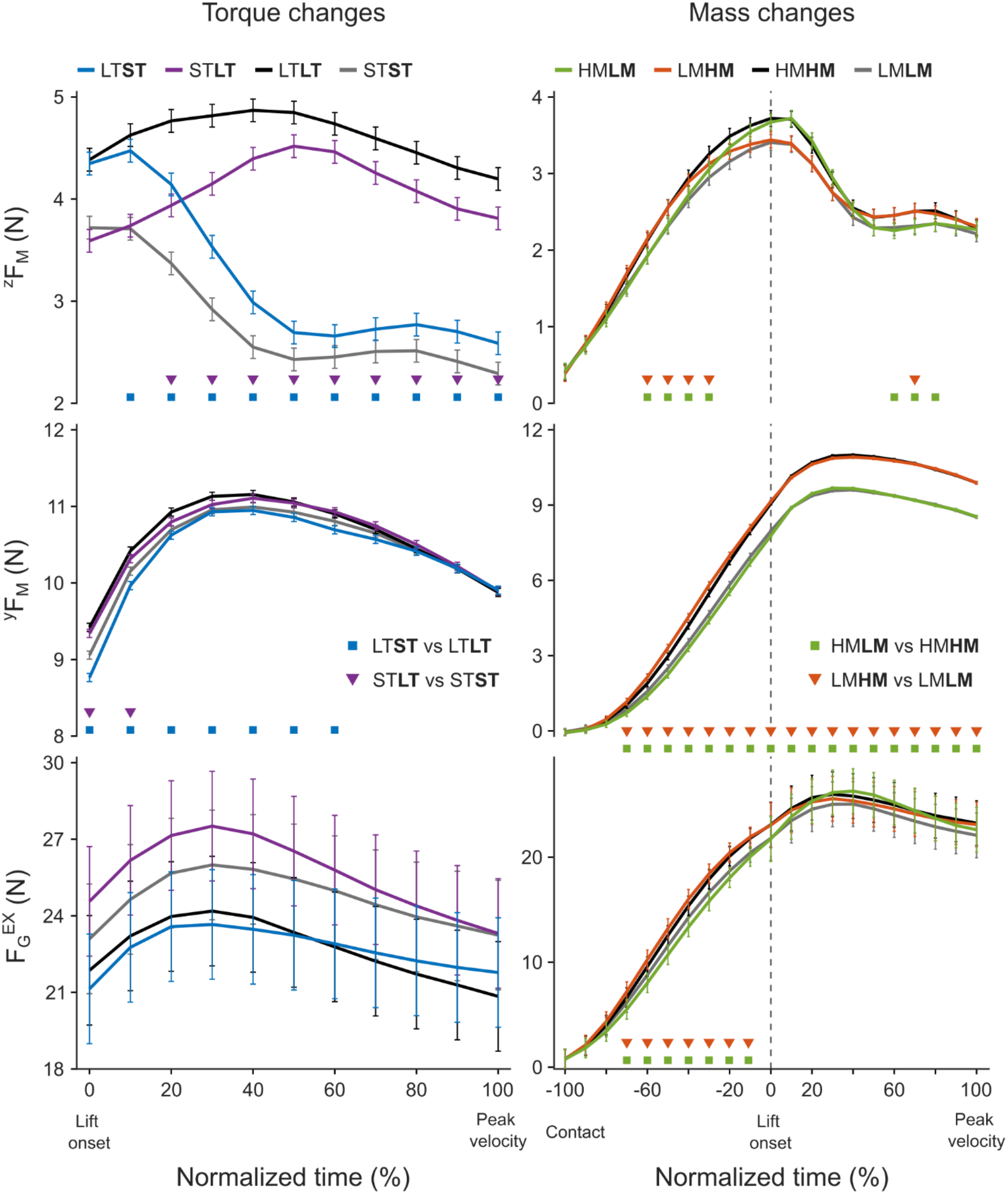
*Statistical analysis of corrective force responses.* Time courses of the estimated marginal means for the normal and vertical components of manipulation force (*^z^F_M_* and *^y^F_M_*, respectively) and excessive grasp force (*F_G_^EX^*) are shown in the top, middle, and bottom rows, respectively. The left column shows the time course of forces for changes in object torque, with time normalized from lift onset (0%) to peak vertical velocity (100%). The right column shows the time course of forces for changes in object mass, with time normalized from object contact (-100%) to peak vertical velocity (100%); the vertical dashed line denotes lift onset (0%). Each trace denotes the estimated marginal mean for a single experimental condition, estimated from all trials per condition across all subjects using linear mixed models. Error bars denote standard errors of the estimated marginal means. Symbols denote time points at which pairwise comparisons between two experimental conditions were statistically significant at p < 0.01 (blue squares: LT**ST** versus LT**LT**; purple triangles: ST**LT** versus ST**ST**; green squares: HM**LM** versus HM**HM**; orange triangles: LM**HM** versus LM**LM**). Experimental conditions are color coded using the same format as Figure 2.

Consistent with **Figure 3**, the clearest corrective force responses occurred in ^z^*F_M_*. ST**LT** (purple lines) started to elicit significantly different ^z^*F_M_* from ST**ST** (gray lines) at approximately 20% of the lift, whereas ^z^*F_M_* from LT**ST** (blue lines) started to differ from LT**LT** (black lines) at approximately 10% of the lift (**Fig. 4**, top left; purple triangles and blue squares). In contrast, across-condition differences in *F_G_^EX^* never reached statistical significance (*p*-values > 0.01). These results support the observation that corrective force responses to unpredictable changes in object torque were expressed primarily through ^z^*F_M_* modulation.

Regarding changes in object mass, mass-related SPEs can arise during the loading phase, i.e., before object lift onset. Therefore, trials from all mass conditions were analyzed from object contact through peak vertical velocity (see *Methods*). As done for torque-change trials, we compared conditions with the same previous-trial mass but different current-trial masses: HM**LM** versus HM**HM** (green squares) and LM**HM** versus LM**LM** (orange triangles). Regardless of the direction of the mass prediction error, differences in both *^y^F_M_* and *F_G_^EX^* emerged before object lift onset around 30% of the loading phase. This early covariation is consistent with previous work showing that grip and load forces scale together during the loading phase (Westling & Johansson, 1984). However, after object lift onset, the concurrent modulation of *^y^F_M_* and *F_G_^EX^* stopped: while condition-dependent differences in *^y^F_M_* persisted throughout object lift, differences in *F_G_^EX^* did not. This indicates that, once the object had been lifted and subjects could perceive its mass, subsequent force adjustments were selectively expressed through *^y^F_M_* modulation without a concurrent modulation of *F_G_^EX^*. Together, these results confirm the patterns observed in **Figure 3**: sensory feedback acquired through object manipulation was used to correct previous-trial biases primarily through modulation of *F_M_* rather than *F_G_^EX^*.

Lastly, we estimated the latency of corrective force responses. For torque changes, corrective ^z^*F_M_* responses occurred later when torque was larger than expected (ST**LT:** 91 ms after lift onset) than when it was smaller than expected (LT**ST**: 47 ms; paired t-test: t_19_ = −19.26, p < 0.001; **Fig. 5A**). For mass changes, corrective ^y^*F_M_* responses also differed according to the directional mass change, occurring later when mass was heavier than expected (LM**HM**: 108 ms after contact) than when it was lighter than expected (HM**LM**: 90 ms; paired t-test, t_19_ = −8.76, p < 0.001; **Fig. 5B**).

**Figure 5.**
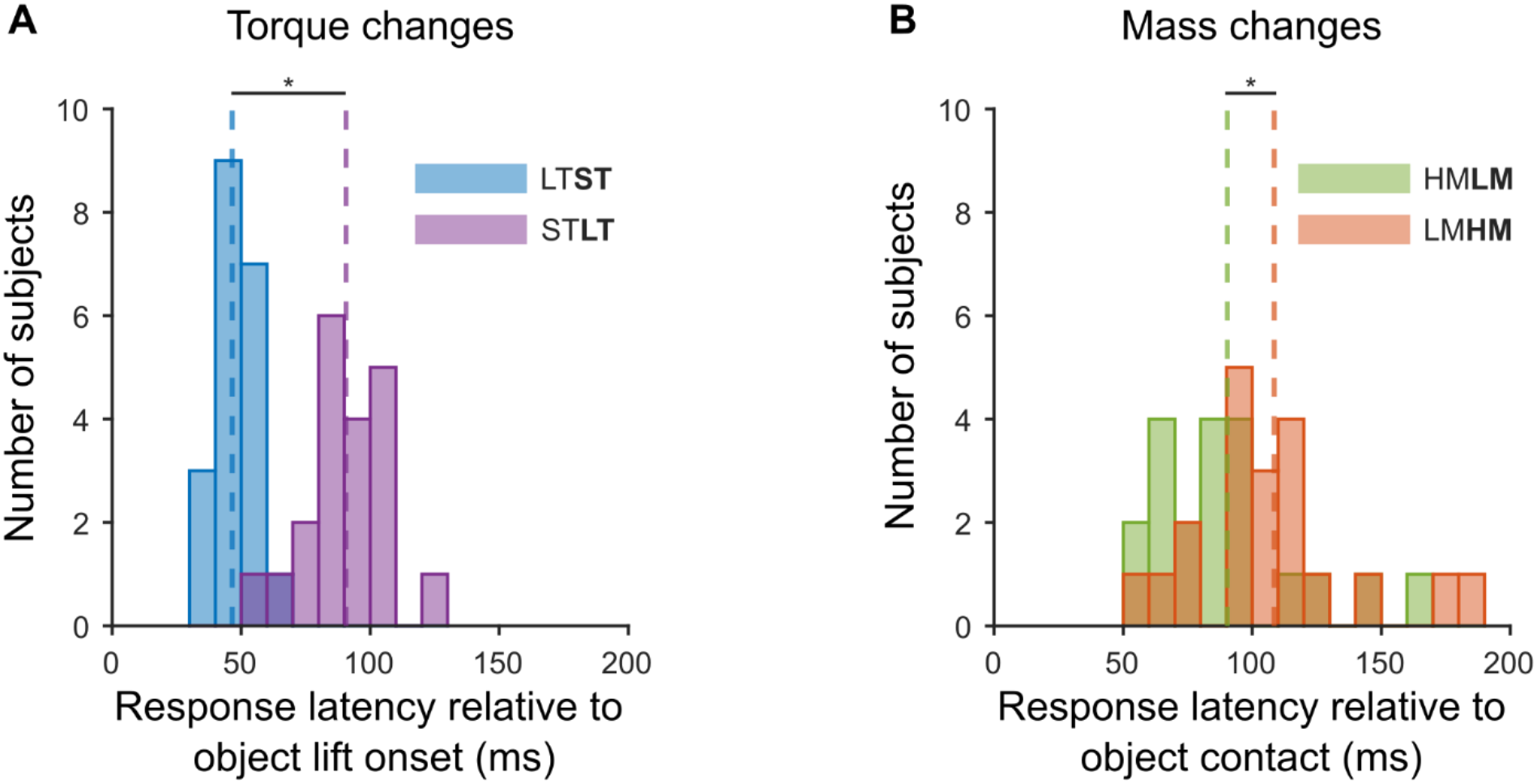
*Latencies of corrective force responses to sensory prediction errors*. **A** and **B** are frequency distributions of corrective *^z^F_M_* and *^y^F_M_* responses from all subjects for the torque and mass conditions, respectively. Vertical dashed lines denote the mean corrective force response latency across subjects. Experimental conditions are color coded using the same format as Figure 2. Asterisks denote statistical significance at p < 0.01.

## Discussion

In this work, we asked whether the distinct mechanisms underlying the predictive modulation of grasp and manipulation forces to object properties are preserved or altered during rapid corrective responses to sensory prediction errors (SPEs). We found that when sensory predictions were incorrect, corrections were expressed primarily through manipulation force modulation, whereas excessive grasp force remained comparatively stable once the object was lifted. This pattern directly mirrors our findings when object properties were predictable (Noll et al., 2024). This suggests that the same mechanisms drive the modulation of grasp and manipulation forces regardless of the predictability of object properties as indicated by the following two phenomena. First, SPEs related to object torque and mass elicited long-latency reflex corrective changes in manipulation force that approached values appropriate for the current object property. As sensory information about the current object property became available following object lift onset, the previous-trial biases in manipulation force were corrected for and reduced. Second, excessive grasp force exhibited little to no correction after object lift onset, despite showing adjustments associated with erroneous anticipatory manipulation force modulation before lift onset. Although grasp and manipulation forces covaried during the loading phase, particularly following unexpected changes in object mass, this coupling stopped once the object was lifted even though the actual object mass could be sensed. Thus, the nervous system selectively adjusts the force component most relevant for correcting the sensory prediction error. Importantly, these results further show, for the first time, that rapid corrective digit force responses preserve the functional organization observed during anticipatory control.

The timing of the manipulation force corrections provides insight into the neural mechanisms underlying these corrective responses. Following unexpected changes in object torque, corrections in the manipulation force component controlling object orientation emerged approximately 50-90 ms after lift onset (**Fig. 5A**). Similarly, following unexpected changes in object mass, corrections in the vertical manipulation force component emerged approximately 90-100 ms after object contact (**Fig. 5B**). These latencies fall within the range typically associated with long-latency feedback responses, which are commonly studied in proximal arm muscles, but have also been observed at similar latencies in wrist and hand muscles (Omrani et al., 2014; Pruszynski & Scott, 2012). However, in classical perturbation studies, response latency can depend on the muscles measured and the behavioral context in which the perturbation occurs. In our task, subjects knew that object properties were unpredictable on every trial, whereas the probability and predictability of perturbations vary across classical perturbation paradigms and can influence long-latency feedback responses (Crevecoeur et al., 2016; Forgaard et al., 2016). Nonetheless, the observed latencies are consistent with rapid sensorimotor feedback involving long-latency pathways driven by tactile and proprioceptive mechanoreceptors. The earliest correction (∼50 ms) is too rapid to be primarily driven by visual feedback of changes in object position and/or orientation, although vision could contribute to later components of the response.

The selectivity of manipulation force corrective responses provides insights about the context sensitivity of long-latency feedback responses. It is well established that these responses are not stereotypical reactions to sensory inputs. Rather, they are flexibly adapted to the behavioral goal and the mechanical consequences of the perturbation. For example, responses to the same perturbation are larger when it moves the hand away from, rather than toward, the intended reaching target (Pruszynski et al., 2014; Weiler et al., 2015). Thus, the effect of rapid feedback-driven responses depends on what needs to be corrected. A novel contribution of the present work is the extension of this framework to dexterous object manipulation. Our findings show that, rather than producing a global correction across grasp and manipulation forces, SPEs produced force corrections that were directed toward the manipulation force component most relevant to the task. Specifically, when a torque larger or smaller than expected altered object orientation, force corrections were expressed primarily through the manipulation force component which contributes to orientation control (**Supplemental Figure 3**). Similarly, encountering an object mass that was larger or smaller than expected altered the forces required to lift the object: this SPE triggered force corrections that were expressed primarily through the manipulation force component that controls vertical object translation. In both cases, excessive grasp force exhibited little to no modulation after lift onset.

Further evidence for task-dependency of corrective manipulation force responses is the modulation of their latencies as a function of the directional change in object property. Specifically, object orientation-related corrective responses occurred 44 ms later for unexpectedly large than small torques, and object lifting-related corrective responses occurred 18 ms later for unexpectedly heavy than light masses (**Fig. 5A** and **B**, respectively). This suggests that rapid feedback during object manipulation selectively targets task-relevant control variables, enabling efficient and directional compensation for specific SPEs. We speculate that this phenomenon might reflect differences in the time it takes to process information provided by somatosensory and tactile inputs to release a task-appropriate corrective action.

The absence of systematic corrections in excessive grasp force during object manipulation is consistent with optimal feedback control and the minimal-intervention principle (Diedrichsen, 2007; Scott, 2004; Todorov & Jordan, 2002). Under this framework, not every error needs to be corrected. Instead, feedback responses are expected to preferentially correct deviations that threaten task success. In our task, errors in object position or orientation do require adjustments in manipulation force. By contrast, grasp force remained well above the minimum level required to prevent slip well before the object was lifted (**Supplemental Figure 4**). Therefore, when excessive grasp force is far above the minimum grasp force sufficient to prevent object slip, correcting excessive grasp force may provide little additional benefit in terms of grasp stability. The dissociation between grasp and manipulation force control therefore appears to reflect task-dependent feedback control rather than a general difference in the sensitivity of the two forces to sensory feedback. Classical studies of precision grip show that grip force can be adjusted rapidly when grasp stability is threatened. For example, unexpected increases in object slip risk evoke increases in grip force within approximately 60-90 ms from contact and during the loading phase, which are driven primarily by somatosensory signals from the digits (Cole & Abbs, 1988; Johansson & Westling, 1987, 1988b). In our task, changes in object properties affected both slip risk and object pose. Nevertheless, the large excessive grasp force (i.e., the large safety margin) reduces the need for rapid corrective responses. Even after lift onset, when subjects had access to both the direction and magnitude of the SPE, they still did not correct excessive grasp force. We note that this pattern is not specific to subjects’ inability to predict object properties on a trial-to-trial basis, as subjects maintained a similar safety margin when object properties were predictable (Noll et al., 2024).

Together, our findings point to a novel framework of dexterous manipulation control based on a temporal division of labor between attaining grasp stability and controlling object pose. Establishing a large excessive grasp force – although inefficient from an energy cost perspective – may reduce the need for subsequent grasp force corrections. This would allow online feedback monitoring to focus on adjusting manipulation force to control object position and orientation. Thus, although both goals must be achieved simultaneously to perform dexterous manipulation, the coordination of grasp and manipulation forces appears to be organized in a sequential fashion: grasp stability is established *before* manipulation onset, followed by object pose control’s greater reliance on sensory feedback *during* manipulation. Such an organization could potentially reduce online control demands while providing an efficient allocation of neural resources. However, this strategy may be less advantageous for tasks that require more flexible, continuous regulation of grasp force, e.g., in-hand manipulation, where maintaining a large excessive grasp force may interfere with finger motions needed to reposition the object.

As the same organization of grasp and manipulation force modulation is found regardless of whether subjects can or cannot anticipate object property on a trial-to-trial basis, we speculate that anticipatory and reactive control of dexterous manipulation may rely on overlapping neural mechanisms. Evidence from human neuroimaging and noninvasive brain stimulation, as well as intracortical recordings in nonhuman primates, support this proposition, i.e., the involvement of a distributed sensorimotor network in predictive and feedback control. During object lifting, unexpected changes in object mass recruit distinct cortical and cerebellar regions associated with SPEs and subsequent force corrections: inferior parietal cortex responds to mismatches between predicted and actual sensory consequences, whereas primary motor and somatosensory cortices and the cerebellum are differentially engaged depending on the required corrective response (Jenmalm et al., 2006). Complementary evidence from noninvasive brain stimulation indicates that M1 and S1 contribute to coordinating digit forces with fingertip position during dexterous manipulation (Parikh et al., 2020). Intracortical recordings further show that M1 contributes to rapid feedback responses that incorporate both the mechanical consequences of a perturbation and the behavioral goal of the movement in humans (Pruszynski et al., 2011) and monkeys (Pruszynski et al., 2014; Omrani et al., 2014). However, whether and how these sensorimotor circuits would differentially generate the functionally distinct grasp and manipulation forces remains unknown. Determining the neural representations underlying their distinct modulation during anticipatory and corrective control is therefore an important direction for future work.

Dexterous manipulation remains a challenge in robotics (Ahmed et al., 2026; A. G. Billard, 2024; A. Billard & Kragic, 2019; Huang et al., 2025; Kadalagere Sampath et al., 2023; Li et al., 2022; Welte & Rayyes, 2025; Yang et al., 2018). For robotic grippers, as well as for users of prosthetic hands and clinical brain-computer interfaces with grasping effectors, successful object manipulation requires both maintaining a stable grasp and correcting errors in object position and orientation. Our results suggest that these functions may benefit from being controlled separately. For example, a robotic or prosthetic controller could maintain sufficient grasp force to prevent slip while selectively adjusting manipulation forces when artificial sensory feedback indicates that the object is moving or tilting unexpectedly. This organization could prevent unnecessary changes in grasp force while supporting rapid, task-specific corrections of object pose. Such functional separation may therefore provide a foundation for developing bio-inspired control principles for prosthetic and robotic hands, complementing recent approaches that use tactile feedback for adaptive grasp stabilization and manipulation (Lach et al., 2022; Zhao et al., 2025). However, this strategy may be less advantageous for tasks requiring flexible regulation of grasp force, such as in-hand manipulation, where a large grasp-force safety margin could constrain the finger motions needed to reposition the object. Thus, effective controllers may need to adapt the balance between grasp stability and flexible modulation to task demands. More broadly, our findings may inform the design of controllers that combine predictive control with sensory feedback to achieve stable yet flexible object manipulation. Overall, our work suggests that anticipatory and corrective control share a common functional organization during dexterous manipulation.

## Supplemental Material

**Supplemental Figure 1.**
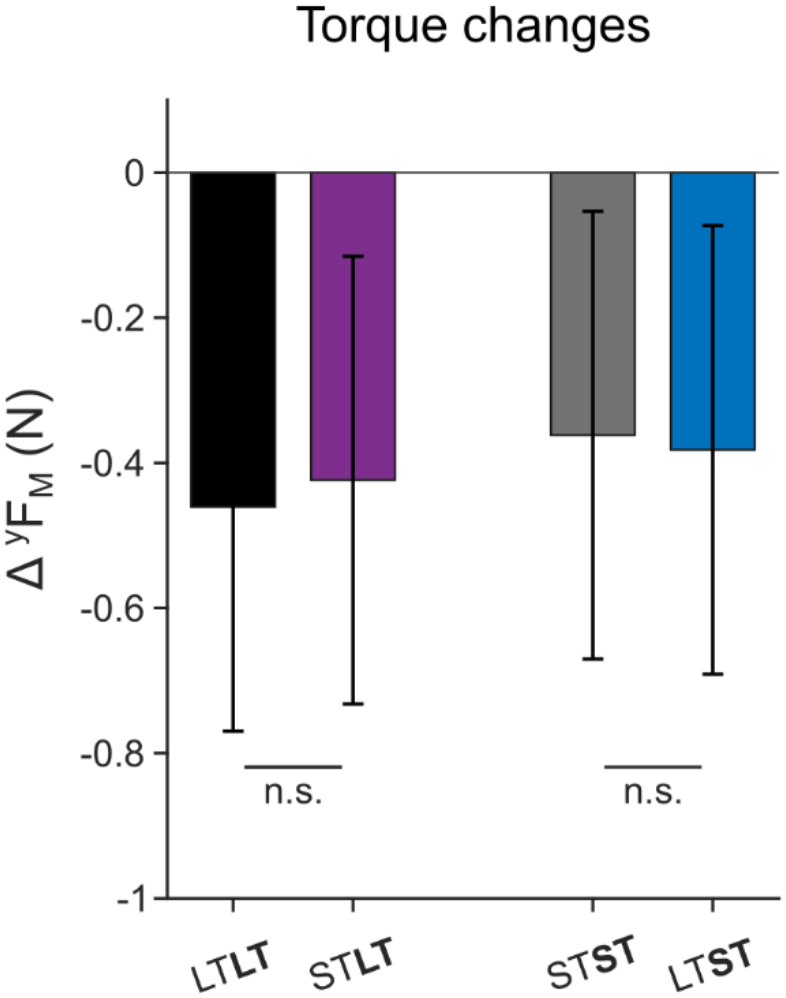
*^y^F_M_ is not modulated as a function of changes in object torque*. The vertical-tangential *F_M_* component, *^y^F_M_*, can contribute to object position (vertical translation) and orientation control. However, based on our previous work (Noll et al., 2024), we expected *^y^F_M_* to be modulated only as a function of changes in object mass, which would affect position control, but not torque. For the analysis of mass-change trials, we used *^y^F_M_* during the load phase whereas for torque-change trials we used Δ*^y^F_M_* at object lift onset i.e., the difference between the index finger and thumb vertical-tangential *F_M_* component. As expected, *^y^F_M_* was significantly modulated to changes in object mass (**Fig. 4**). In contrast, Δ*^y^F_M_* was not significantly modulated to changes in object torque. Each bar in the plot denotes the estimated marginal mean for a single experimental condition, estimated from all trials per condition across all subjects using linear mixed models (see *Methods*). Error bars denote standard errors of the estimated marginal means. None of the same-current object property comparisons revealed a significant modulation of Δ*^y^F_M_* (p > 0.05). Experimental conditions are color coded using the same format as **Figure 2**.

**Supplemental Figure 2.**
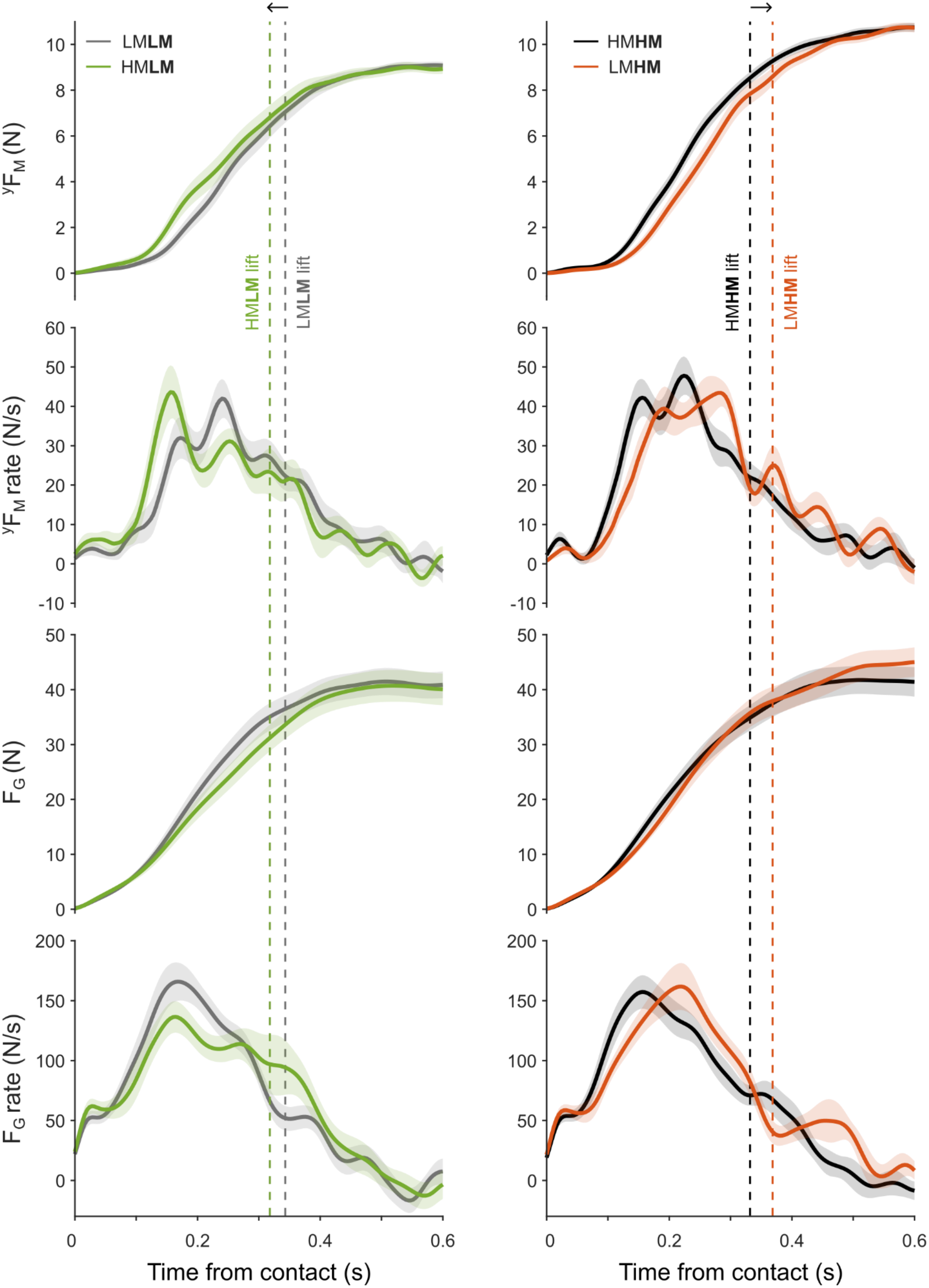
*Time courses and rates of vertical manipulation and grasp forces.* The left column shows the light-mass conditions (LM**LM**, gray; HM**LM**, green), and the right column shows the heavy-mass conditions (HM**HM**, black; LM**HM**, orange). From top to bottom, plots show the vertical component of manipulation force (*^y^F_M_*), *^y^F_M_* rate, grasp force (*F_G_*), and *F_G_* rate. Time courses are aligned to object contact (0 s). Vertical dashed lines denote object lift onset for each condition. For this subject, object lift onset occurred earlier than expected when the mass was lighter than expected (left pointing arrow). In contrast, object lift onset occurred later than expected when the mass was heavier than expected (right pointing arrow). Each trace denotes the mean across trials from the representative subject (S6) shown in **Figure 2**; shaded regions denote the within-subject standard error across trials.

**Supplemental Figure 3.**
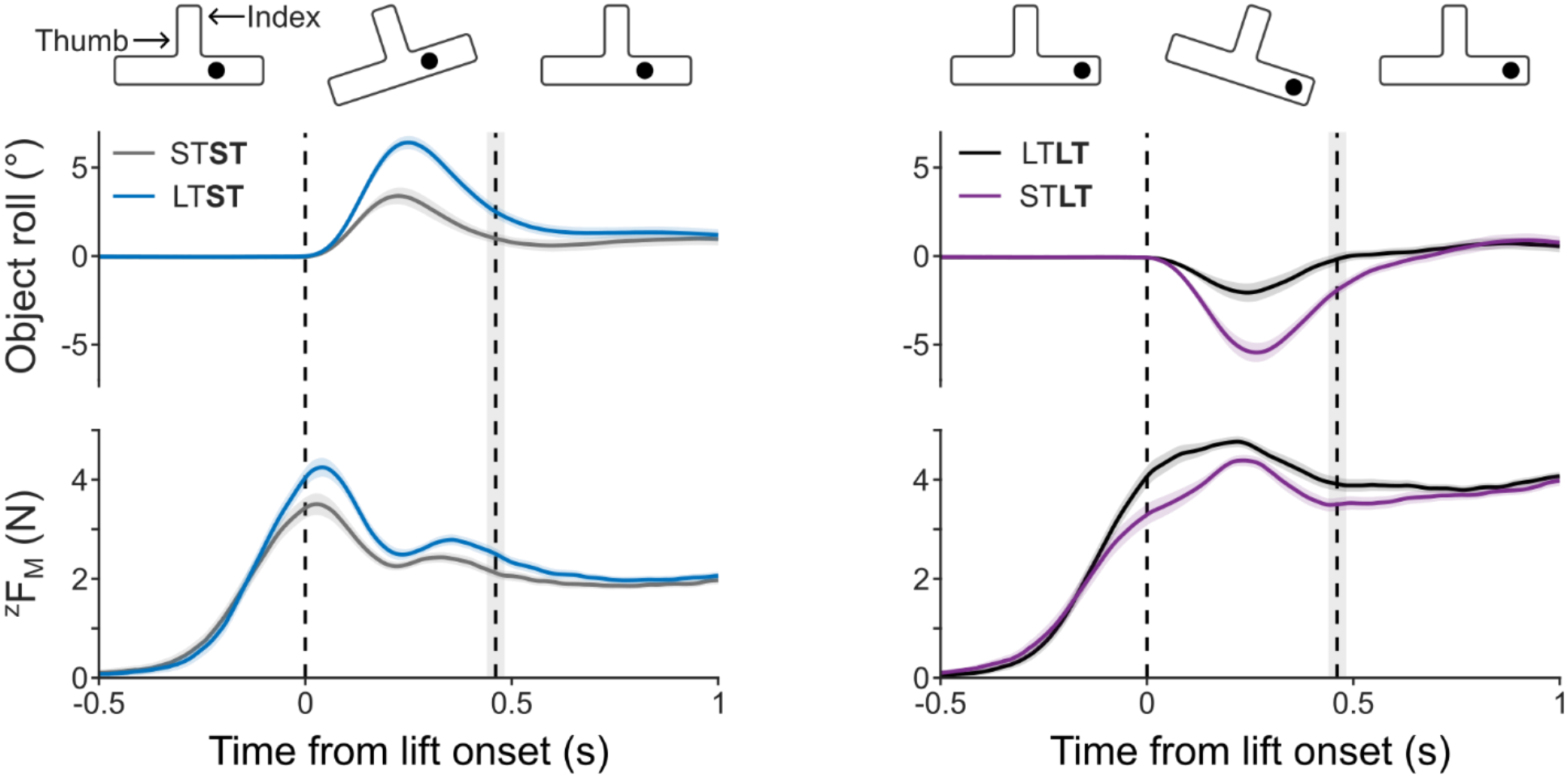
*Object roll and manipulation force during changes in object torque.* The left column compares ST**ST** (gray) and LT**ST** (blue) trials, whereas the right column compares LT**LT** (black) and ST**LT** (purple) trials. Schematics above the plots illustrate object orientation during the lift. The circle within each schematic represents the added mass, which was hidden from the subject’s view. Top and bottom rows show object roll and the normal component of manipulation force (*^z^F_M_*) responsible for object orientation control. Object roll and *^z^F_M_* time courses are aligned to object lift onset (0 s; left vertical dashed line). The right vertical dashed line denotes the average peak object vertical velocity across all subjects with the shaded region corresponding to the standard error across subjects. Positive and negative object roll correspond to counterclockwise and clockwise rotation, respectively, from the subject’s perspective. Because the unpredictable sequence consisted of two torque magnitudes, we speculate that subjects prepared a compensatory torque at object lift onset that approximated the mean of the two magnitudes. Such strategy would minimize object roll when the torque was greater than expected but would have generated an object roll in the opposite direction of the external torque when the object torque was smaller than expected. When the current trial **ST** (left column) was preceded by a large torque trial (LT), subjects expected a large torque and overcompensated by generating a torque using ^z^*F_M_* (blue trace, bottom row) greater than necessary to minimize object roll. As a result, the object rolled in the opposite direction of the external torque. In contrast, when the current trial **LT** (right column) was preceded by a small torque trial (ST), subjects expected a small torque as indicated by the small ^z^*F_M_* (purple trace, bottom row). This resulted in a large object roll in the direction of the external torque. Each trace denotes the mean across all subjects; shaded regions denote standard error of the mean. Experimental conditions are color coded using the same format as **Figure 2**.

**Supplemental Figure 4.**
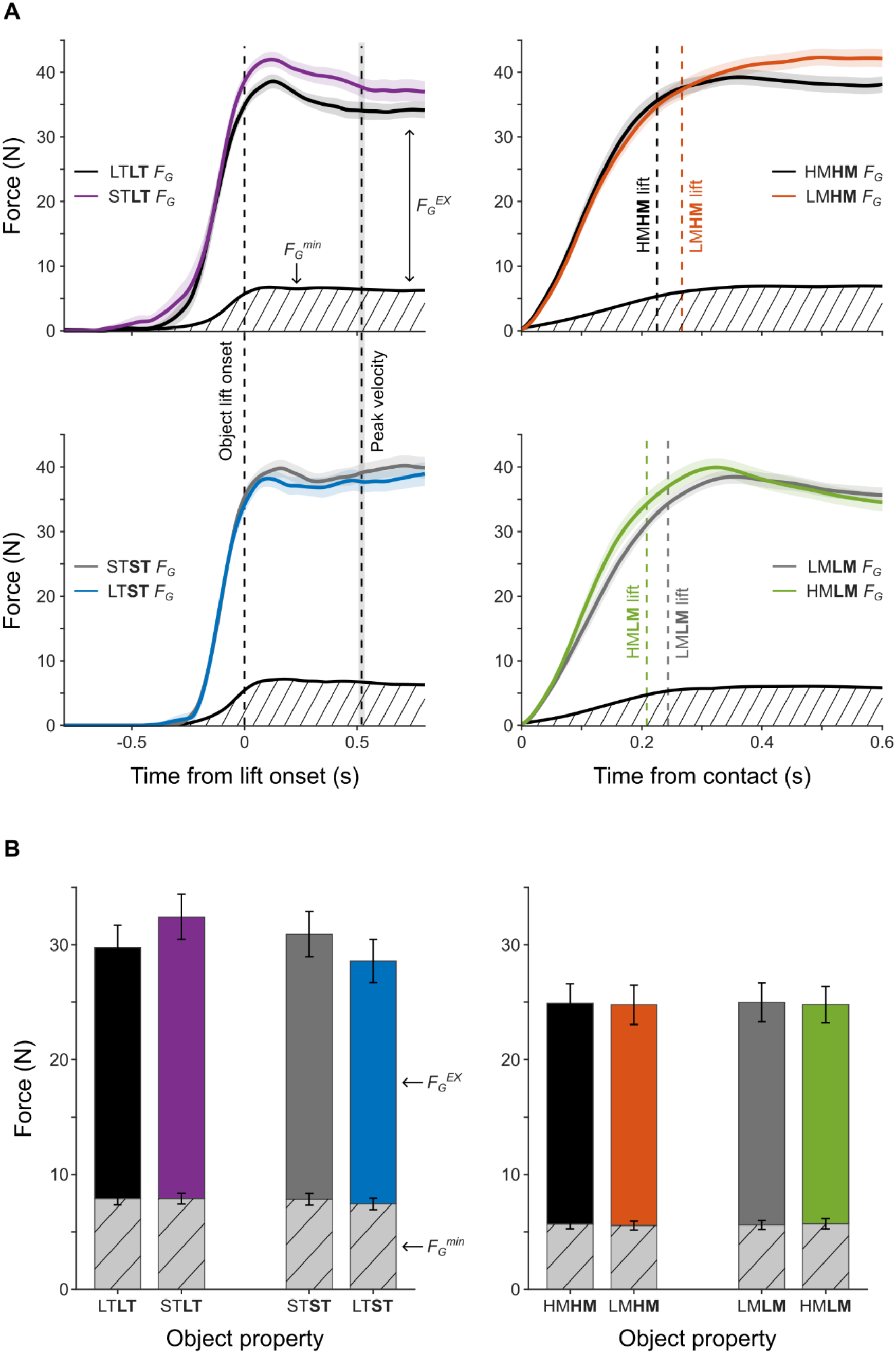
*Excessive grasp force is much greater than the minimum required to prevent object slip.* **A.** Time courses of grasp force (*F_G_*) for changes in object torque (left column) and mass (right column) for a representative subject (S4) for all experimental conditions. *F_G_^EX^* is the difference between grasp force (*F_G_*; colored traces) and the minimum grasp force required to prevent slip (*F_G_^min^*; black lines). Data from torque conditions are aligned to object lift onset (0 s; left vertical dashed line), whereas data from mass conditions are aligned to object contact (0 s). In the torque-change trials, the second vertical dashed line denotes peak object vertical velocity. The gray shaded region corresponds to the standard error across trials. In the mass-change trials, vertical dashed lines denote average object lift onset across trials for conditions in which the object was heavier or lighter than expected (orange and green plots, respectively) and consecutively same heavy or light object properties (black and gray plots, respectively). **B.** The bottom row shows *F_G_^min^* (hatched portions) and *F_G_^EX^* (upper portions) for each condition. Forces were measured at lift onset for torque-change trials and when *^y^F_M_* first reached 80% of the reference force during loading for mass-change trials (as done for data shown in **Figure 2**). Error bars denote standard error across trials. Note that the magnitude of *F_G_^EX^* and *F_G_^min^* are similar to those observed in our previous work when object properties are predictable (Noll et al., 2024). Experimental conditions are color coded using the same format as **Figure 2**.

